# An interpretable model of T-cell receptor MHC-I recognition predicts clinical response to immune checkpoint blockade

**DOI:** 10.64898/2026.12.01.770633

**Authors:** Sully F. Chen, Robert J. Steele, Eric K. Oermann

## Abstract

Adaptive CD8^+^ T-cell immunity relies on two coupled events: presentation of intracellular peptides by class I human leukocyte antigen (HLA) molecules and engagement of the resulting peptide–HLA (pMHC) complex by a T-cell receptor (TCR). Although modern pMHC presentation prediction models are highly performant, generalizing from sequence inputs to TCR–pMHC recognition, effector function, and immunotherapy benefit remains an open challenge for even the largest, most sophisticated models. We present an alterantive predictive paradigm using a small, interpretable model that embeds and compares sequence windows across peptide, HLA, and complementarity-determining region 3 (CDR3) sequences to model TCR–pMHC recognition and T-cell response. Requiring no large-scale pretraining and orders of magnitude less compute, our model outperforms fine-tuned protein-language-model baselines on held-out TCR recognition benchmarks and transfers zero-shot to *ex vivo* viral multimer binding, cytotoxicity, and cytokine release assays. When applied to pretreatment intratumoral TCR*β* repertoires and neoantigen targets across four immune checkpoint blockade cohorts, LAMINA-TCR predicts clinical response, exceeding external pan-epitope TCR baselines, dedicated pMHC-only predictors, and repertoire ecology controls. Together, these findings represent a transparent framework spanning molecular TCR binding to patient-level immunotherapy response, and challenge the paradigm of naively using language models for on biological sequence tasks.

## 1 Introduction

Peptides generated from intracellular protein turnover are loaded onto class I human leukocyte antigen (HLA) molecules and trafficked to the plasma membrane, creating peptide–HLA (pMHC) ligands monitored by cytotoxic CD8^+^ T lymphocytes^1^. However, pMHC complexes represent only the first half of immune recognition; a T cell must engage the presented complex to trigger downstream effector signaling. Computational pMHC predictors estimate ligand binding and presentation reliably^2–4^, yet specifying which TCR clonotypes will recognize a given epitope remains challenging. Incorporating the TCR introduces substantial sequence diversity across the hypervariable complementarity-determining regions. Recent community evaluations such as the IMMREP benchmarks^5–7^ highlight steady gains on within-distribution antigens, often employing large pretrained protein language models (pLMs) ^8,9^. Pretraining pLMs requires massive amounts of compute, often relying on dedicated compute clusters ^10–12^. Moreover, while deep-learning TCR–epitope predictors and pLMs often perform well in-distribution, they struggle to generalize to novel epitopes ^13–16^, and their inner workings remain difficult to interpret reliably ^17–19^.

Interpretability itself can make predictions more useful by allowing one to ascertain which sequence interactions across peptide, HLA, and T-cell receptor contribute to a score. Modern neural predictors are often difficult to inspect, and post-hoc explanations are not guaranteed to be faithful^20–22^. An interpretable-by-design model instead builds interpretability directly into the forward computation rather than approximating it afterward^18^.

Here, we train adapted LAMINA ^23^ models (LAMINA-TCR) for single-chain CDR3*β* and paired CDR3*αβ* recognition from public interaction corpora and evaluate them across progressively translational settings. LAMINA models consist of an additive collection of cross-chain bilinear interactions, with coefficients constrained by shared embeddings and convolutional parameterization. This architecture naturally emphasizes the pairwise interaction structures that are presumed to be native to many of the underlying tasks associated with pMHC and T-cells. First, we benchmark single- (*β*-only) and paired-chain discrimination against task-fine-tuned pLM baselines trained on identical training sets on IMMREP23^6^. Second, we test zero-shot transfer of frozen logits to *ex vivo* TetTCR-SeqHD^24,25^ multimer staining and IEDB^26^ cytotoxicity, IL-2, TNF-*α*, and IFN-*γ* release assays. Finally, we evaluate whether LAMINA-TCR predicts clinical response to immune checkpoint blockade directly from pretreatment patient tumor repertoires and neoantigens, comparing against published pan-epitope TCR predictors, dedicated pMHC-only predictors, neoantigen burden, and TCR repertoire ecology metrics. We demonstrate that when trained on identical training sets, LAMINA-TCR outperforms all fine-tuned pLM comparators and generalizes more robustly while using 100-million times less compute. Additionally, LAMINA-TCR recognition scores better generalize to prediction of cytotoxicity and cytokine release. Lastly, LAMINA-TCR predicts clinical response to inhibitors of programmed cell death protein 1 (PD-1), programmed death ligand 1 (PD-L1), and cytotoxic T-lymphocyte associated protein 4 (CTLA-4) in melanoma and urothelial carcinoma patients, with superior discrimination compared to existing models of TCR–pMHC recognition.

## 2 Results

LAMINA-TCR accepts up to four amino-acid tracks: a 34-residue class I HLA groove pseudosequence^27^, a peptide antigen, a TCR CDR3*β* chain, and optionally the paired TCR CDR3*α* chain (Fig. 1a). Amino-acid identity and sequence-position embeddings are summed at every residue and projected via bias-free convolutional banks spanning window widths 1–16 into latent motif vectors. Between each distinct pair of chains, all cross-chain motif inner products are weighted by a learned pair matrix (Fig. 1a), normalized by valid window-pair counts, and summed across pairs before adding a scalar bias. Consequently, single-chain CDR3*β* and paired CDR3*αβ* predictors aggregate three and six pairwise interaction branches, respectively, defining a family of length-normalized bilinear operators that support fast pooled evaluation (Methods).

**Figure 1:**
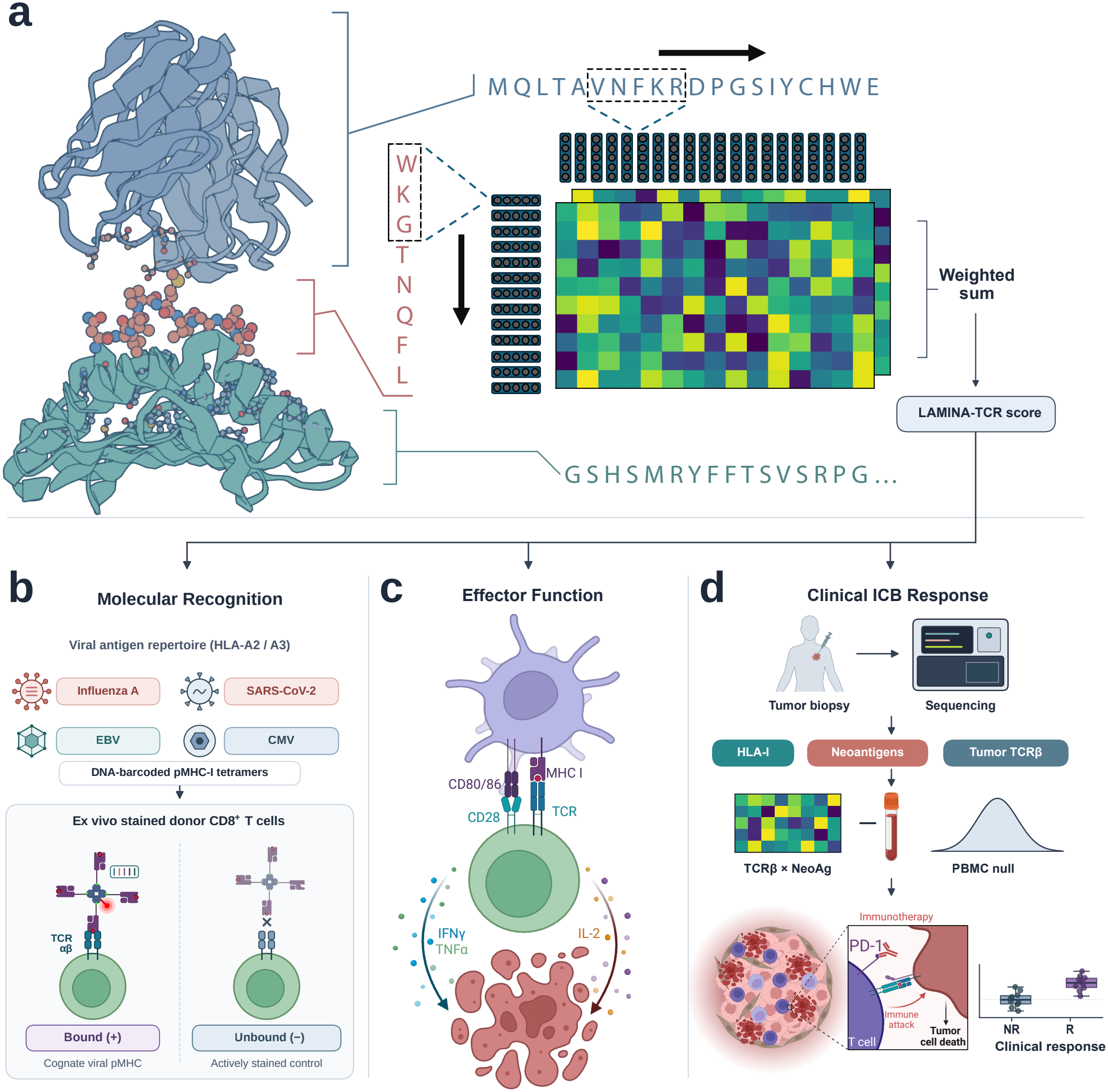
Overview of the LAMINA-TCR architecture and translational evaluation. **a**, Structural schematic of the TCR–peptide–class I HLA complex (TCR, peptide, and HLA groove pseudosequence) mapped to amino-acid sequence tracks. Sliding sequence windows are projected into latent motif vectors, and cross-chain motif inner products form pairwise interaction matrices combined via a length-normalized weighted sum into a single interpretable LAMINA-TCR score used downstream without task-specific retraining (**b–d**). **b**, Molecular recognition validation: zero-shot modeling of *ex vivo* staining of human donor CD8^+^ T cells with DNA-barcoded HLA-A2 and HLA-A3 viral pMHC-I tetramers (influenza A, SARS-CoV-2, EBV, and CMV), contrasting bound paired TCR*αβ* complexes (+) against unbound, actively stained observed-zero controls (*−*). **c**, Zero-shot transfer of LAMINA-TCR scores to T-cell effector function, linking pMHC–TCR engagement to cytokine secretion (IFN-*γ*, TNF-*α*, and IL-2) and target-cell cytotoxicity. **d**, Clinical immune checkpoint blockade (ICB) pretreatment tumor biopsy and sequencing supply patient HLA-I alleles, candidate neoantigens, and intratumoral TCR*β* repertoires; the patient TCR*β ×* neoantigen score matrix is calibrated against an external peripheral-blood PBMC null to predict clinical response (non-responder [NR] vs. responder [R]; inset: anti-PD-1 immunotherapy enabling CD8^+^ T-cell attack and tumor cell death in the tumor microenvironment). Portions of this figure were created in BioRender ^28^.

We evaluate LAMINA-TCR on tasks spanning *ex vivo* molecular specificity to patient outcomes of clinical checkpoint blockade (Fig. 1b–d). We compare against core Hi-TPH ^9^ models, which are trained on 8–10-residue peptides, with held-out benchmark and functional evaluations enforcing the shared 10-residue ceiling required by these released pLM checkpoints. To evaluate zero-shot generalization without task-specific retraining, we test *ex vivo* viral multimer recognition, prediction of T-cell response in functional assays, and predicting clinical response to immune checkpoint blockade in multi-cohort patient populations.

### 2.1 T-cell receptor recognition from single and paired CDR3 sequences

We first tested whether LAMINA-TCR could reliably predict TCR recognition of peptide–HLA complexes. We trained separate models on the Hi-TPH Level II and Level III datasets^9^, which contain CDR3*β* alone or paired CDR3*αβ* sequences, respectively, together with a peptide sequence and an HLA pseudosequence. Each model contains 13.4 and 17.9 million parameters respectively. We compare against the released Hi-TPH task-fine-tuned protein-language-models (pLMs): ESM2, AMPLIFY, ProtBERT, and TAPE checkpoints, containing 7.9–652.7 million parameters, on the corresponding processed IMMREP2023 cohorts ^6^. All models within each comparison were trained and evaluated on identical records.

LAMINA-TCR exceeded every evaluated baseline on TCR-pMHC recognition discrimination metrics (Fig. 2a,b). Notably, on the CDR3*β* cohort of 2,848 records, every baseline remained below 0.60 AUROC (0.575–0.596), whereas LAMINA-TCR achieved AUROC 0.702 and AUPRC 0.441, outperforming the strongest baseline values of 0.596 AUROC (ESM2-35M) and 0.386 AUPRC (ProtBERT). On the paired-chain cohort of 2,978 records, LAMINA-TCR achieved AUROC 0.733 and AUPRC 0.509, compared with baseline maxima of 0.710 AUROC (ESM2-650M) and 0.467 AUPRC (AMPLIFY-350M), while using more than 36-fold fewer parameters than ESM2-650M and lacking any costly pretraining phase.

**Figure 2:**
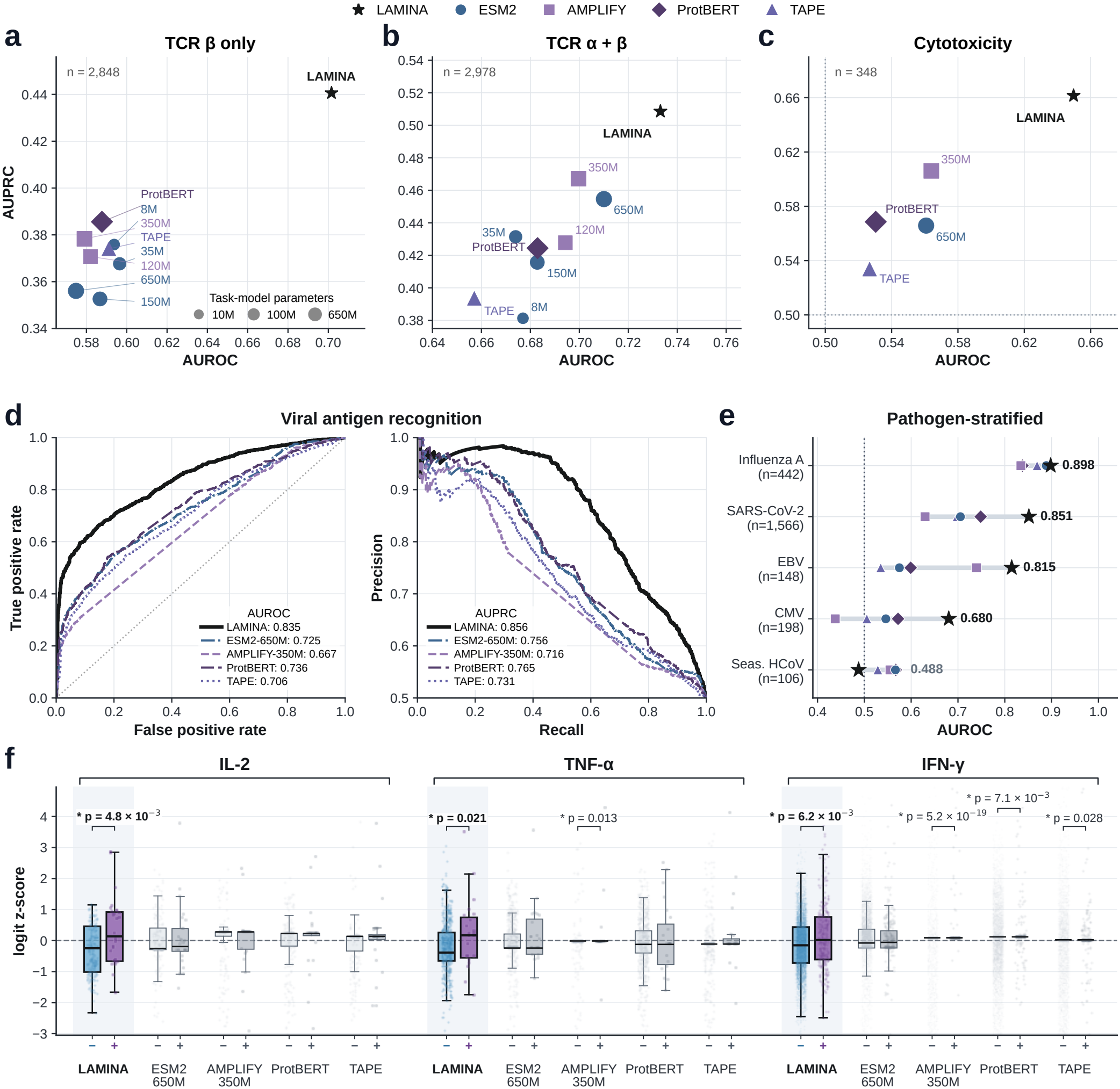
TCR recognition, viral multimer binding, and transfer to receptor-linked functional assays. **a**,**b**, AUROC and AUPRC from the same checkpoint on the processed IMMREP2023 CDR3*β* (*n* = 2, 848) and paired CDR3*αβ* (*n* = 2, 978) cohorts. Symbols identify model families and sizes indicate task-model parameter counts. **c**, AUROC and AUPRC across the five displayed paired-chain models on 174 overlap-free IEDB cytotoxicity-positive associations and 174 synthetic same-HLA receptor mismatches (*n* = 348). **d**, ROC and precision–recall curves for 1,235 positive and 1,235 strict observed-zero TetTCR-SeqHD viral multimer associations. These multimer observations are distinct from the functional assays in **c**,**f. e**, Pathogen-stratified AUROC across the same five paired-chain models on the strict TetTCR-SeqHD comparison. Counts include both classes; annotated values correspond to LAMINA-TCR’s performance. **f**, Within-model, within-assay standardized logits for overlap-free IL-2, TNF-*α*, and IFN-*γ* release positives (+; 27, 22, and 259 positives) and all eligible same-HLA mismatch controls (*−*; 186, 477, and 5,463 unique controls, weighted by 1*/k*_*i*_ per anchor for exact positive–control balance). Boxes span the anchor-weighted interquartile range, whiskers reach the most extreme observations within 1.5 interquartile ranges of the box, and points show individual observations. Brackets denote one-sided Wilcoxon signed-rank tests of per-anchor win rate exceeding 0.5 (*P <* 0.05) without multiplicity adjustment under an intersection–union test across all three cytokine assays (*α* = 0.05).

We next evaluated the paired-chain models on the TetTCR-SeqHD data ^25^, which were generated from blood samples collected from human donors before or after COVID-19 vaccination. The authors stained CD8^+^ T cells with panels of DNA-barcoded HLA-A2 and HLA-A3 tetramers carrying viral peptides. Single-cell sequencing linked each cell’s paired TCR *α*- and *β*-chain sequences to the tetramers it bound. For each reported positive receptor–peptide–HLA association, we selected a different receptor with only zero-valued observations for the same peptide–HLA from experiments actively stained with that reagent, producing 1,235 positives and 1,235 strict observed-zero controls (Methods). Notably, this method of negative sampling is more robust than the more commonly taken approach wherein negatives are generated synthetically by mismatched receptor–pMHC pairing without negative assay measurements ^14^; our controls had an explicit zero-valued observation for the receptor–peptide–HLA combination in an actively stained panel, avoiding the pitfalls of synthetic negative generation.

Pooling these external-source TetTCR-SeqHD multimer observations yielded AUROC 0.835 and AUPRC 0.856 for LAMINA-TCR, exceeding all four displayed baselines (compared with 0.736 AUROC and 0.765 AUPRC for ProtBERT; Fig. 2d). Pathogen-stratified evaluation showed that LAMINA-TCR ranked highest among the five displayed paired-chain models for influenza A (AUROC 0.898), SARS-CoV-2 (0.851), EBV (0.815), and CMV (0.680; Fig. 2e). However, recognition of seasonal-coronavirus targets remained close to chance (0.488), demonstrating that the advantage is not uniform across antigen groups.

### 2.2 T-cell receptor recognition scores transfer to receptor-linked functional assays

The recognition of a pMHC complex by a T-cell receptor is an initial molecular step within a broader cytotoxic cascade; we therefore tested whether the recognition scores produced by LAMINA-TCR also correlate with immune responses reported in functional assays. Receptor-linked IEDB records^26^ supplied positive cytotoxicity and cytokine-release readouts, excluding any positive whose normalized sequence input appeared in the Hi-TPH Level III recognition training set (Methods). Because these assays did not provide observed-negative measurements, each cytotoxicity positive was paired with a synthetic same-HLA receptor mismatch, whereas each cytokine positive was compared individually against all eligible same-HLA mismatch donors for the same peptide–HLA via its per-anchor win rate (the fraction of eligible mismatches ranked below the positive, with ties counted as 0.5). On 174 overlap-free cytotoxicity-positive records and their synthetic controls, LAMINA-TCR achieved AUROC 0.650 and AUPRC 0.661, substantially above the four displayed protein-language-model baselines (maxima of 0.564 AUROC and 0.606 AUPRC for AMPLIFY-350M; Fig. 2c).

LAMINA-TCR also ranked overlap-free IL-2, TNF-*α*, and IFN-*γ* release positives above their same-HLA mismatch controls on average (27, 22, and 259 positives evaluated against 186, 477, and 5,463 unique eligible mismatch controls, respectively; mean per-anchor win rates 0.679, 0.662, and 0.554; Fig. 2f). Among the five displayed models, LAMINA-TCR was the only model to rank positives significantly above controls across all three cytokine endpoints at one-sided *P <* 0.05 (IL-2 *P* = 4.8 *×* 10^*−*3^, TNF-*α P* = 0.021, and IFN-*γ P* = 6.2 *×* 10^*−*3^), whereas AMPLIFY-350M failed IL-2 (*P* = 0.081; TNF-*α P* = 0.013, IFN-*γ P* = 5.2 *×* 10^*−*19^), ProtBERT (*P* = 7.1 *×* 10^*−*3^) and TAPE (*P* = 0.028) passed only IFN-*γ*, and ESM2-650M passed none. The same recognition checkpoint was used throughout without assay-specific training. This result demonstrates transfer to receptor–antigen pairs supported by functional readouts.

### 2.3 Prediction of immune checkpoint blockade response from intratumoral TCR–neoantigen recognition

We next sought to answer whether zero-shot LAMINA-TCR recognition scores generalize beyond laboratory binding and functional assays to directly predict patient objective clinical response to immune checkpoint blockade (ICB) directly from pretreatment tumor sequencing, without any fine-tuning or regression on clinical outcomes. To quantify variance in performance and improve generalization, we trained 32 independent pooled-corpus LAMINA-TCR checkpoints (26.8 million parameters each, length limits up to 25 residues for peptide and CDR3 chains) across 66,905 deduplicated positive paired CDR3*αβ*–pMHC interactions spanning 1,751 peptides and 65 HLA class I pseudosequences, holding out all benchmark evaluation records (Methods), and report both the average performance of 32 individual seeds and the full 32-model ensemble score. Because bulk clinical tumor TCR repertoires typically profile only the *β* chain, we scored patient repertoires via each model’s exact *β*-side output, equivalent to evaluating paired inference with zero-padded *α* input.

We assembled all openly accessible pretreatment clinical ICB tumor cohorts containing sequenced HLA class I alleles, intratumoral TCR*β* repertoires, predicted presented HLA-neoantigens, and strict RECIST ^29^ objective response annotations meeting a minimum class-balance requirement of at least five responders (R) and five non-responders (NR), culminating in *N* = 103 unique patients, 32 R and 71 NR. The resulting clinical benchmark spans two deep bulk tumor TCR*β* (immunoSEQ) cohorts—Riaz et al. 2017 (melanoma, nivolumab, *n* = 28: 7 R / 21 NR) ^30^ and Snyder et al. 2017 tumor (urothelial carcinoma, atezolizumab, *n* = 18: 7 R / 11 NR) ^31^—and two bulk tumor RNA-seq cohorts whose TRB repertoires were reconstructed with TRUST4^32,33^—Hugo et al. 2016 (melanoma, anti-PD-1 [pembrolizumab/nivolumab], *n* = 24: 12 R / 12 NR) ^34^ and Van Allen et al. 2015 (melanoma, ipilimumab, *n* = 33: 6 R / 27 NR) ^35,36^—together with matched pretreatment peripheral-blood mononuclear cell (immunoSEQ) samples from Snyder et al. as a non-tumor tissue control (*n* = 20: 7 R / 13 NR). Three smaller public cohorts below the five-per-class threshold were excluded from primary evaluation: Riaz RNA-only non-overlapping patients (2 R / 13 NR), Yost et al. 2019 basal cell carcinoma scTCR-seq (4 R / 3 NR) ^37^, and Caushi et al. 2021 post-neoadjuvant NSCLC scTCR-seq (4 R / 5 NR) ^38^. Training-leakage auditing across all 84,426 candidate mutant neoantigen-pMHC target rows in the four included tumor cohorts (7,240 Riaz, 6,014 Snyder tumor, 61,479 Hugo, 9,693 Van Allen) plus 6,350 target rows in Snyder PBMC identified only a single exact pMHC match in the pooled training/selection corpus (IYLDLPWYL in Hugo; zero in Riaz, Snyder tumor, Van Allen, and Snyder PBMC), removing the possibility of train set leakage artificially boosting results.

Each patient repertoire was scored by comparing its top *k*_*p*_ *≤* 1,000 abundance-ranked canonical CDR3*β* clonotypes against all candidate *≤* 10-mer neoantigen pMHCs, taking the mean of the top *k*_eff_ = min(50, *k*_*p*_) clonotype maxima and subtracting the exact analytical hypergeometric expectation for a size-matched without-replacement sample drawn from an external peripheral-blood PBMC TCR*β* reference bank (24 pretreatment Snyder et al. PBMC donors, top 1,000 clonotypes per donor, strictly excluding the patient’s own donor; Methods; Eq. (4)). Subtracting this exact size-matched external PBMC null removes baseline per-patient offset, neoantigen-panel drift, and repertoire-depth bias without accessing clinical labels or referencing other tumor patients in the cohort. The hypergeometric correction was required due to unequal clonotype sequencing depth among patients. Using the identical size-matched hypergeometric PBMC-calibrated rule (Eq. (4)) over unbounded native logits across top *k*_*p*_ *≤* 1,000 clonotypes (Methods), we also benchmarked five published pan-epitope TCR–pMHC predictors with runnable checkpoints: PISTE-Random^39^, pMTnet ^40^, TABR-BERT^41^, TcrDesign-B^42^, and TCRDiff^43^.

Across the primary tumor cohorts and deep TCR*β* profiling pools, the LAMINA-TCR 32-model ensemble outperformed every external pan-epitope TCR model, pMHC-only EL/BA baseline, neoantigen burden, and TCR clone count (Fig. 3a,b). Across all four tumor cohorts (*N* = 103; responder prevalence 0.311), the 32-model LAMINA-TCR ensemble reached a stratified AUROC of 0.708 (95% CI 0.58–0.82; one-sided within-cohort permutation *P* = 0.0010) and a cohort-*z* pooled AUPRC of 0.501 (95% CI 0.39–0.67), while the average individual model achieved 0.660 *±* 0.052 AUROC (26/32 seeds *P <* 0.05; all 32 seeds *>* 0.50) and 0.471 *±* 0.062 AUPRC, ahead of external TCR models TcrDesign-B (0.634 / 0.399, *P* = 0.025), TABR-BERT (0.572 / 0.401, *P* = 0.14), PISTE-Random (0.496 / 0.349, *P* = 0.53), pMTnet (0.481 / 0.300, *P* = 0.61), and TCRDiff (0.345 / 0.259, *P* = 0.99), as well as MHCflurry EL^3^ (0.615 / 0.449), neoantigen burden log(1 + *T* ) (0.607 / 0.423), published NetMHCpan* ^2^ (0.606 / 0.420), prior pMHC-only LAMINA-BA (0.598 / 0.445) and LAMINA-EL ^23^ (0.594 / 0.420), MHCflurry BA (0.577 / 0.416), and TCR clone count log(1 + *N* ) (0.495 / 0.388). Signal strengthened markedly on deep bulk TCR*β* immunoSEQ cohorts (*N* = 46; 14 R / 32 NR; prevalence 0.304), where the LAMINA-TCR ensemble achieved 0.763 stratified AUROC (95% CI 0.59–0.91, *P* = 0.0020) and 0.616 AUPRC (95% CI 0.44–0.85), with an average individual model score of 0.698 *±* 0.072 AUROC and 0.546 *±* 0.083 AUPRC. The 32-model ensemble exceeded external TCR models, which had AUROCs ranging from 0.299–0.719 and AUPRCs ranging from 0.242– 0.502. Of the external models, TcrDesign-B led with AUROC/AUPRC 0.719 / 0.502 (*P* = 0.013), followed by TABR-BERT 0.679 / 0.476 (*P* = 0.033). Controls consisting of neoantigen burden (0.565 / 0.387), TCR clone count (0.562 / 0.515), and all pMHC-only baselines (0.482–0.549 AUROC) demonstrated poor performance on immunoSEQ cohorts.

**Figure 3:**
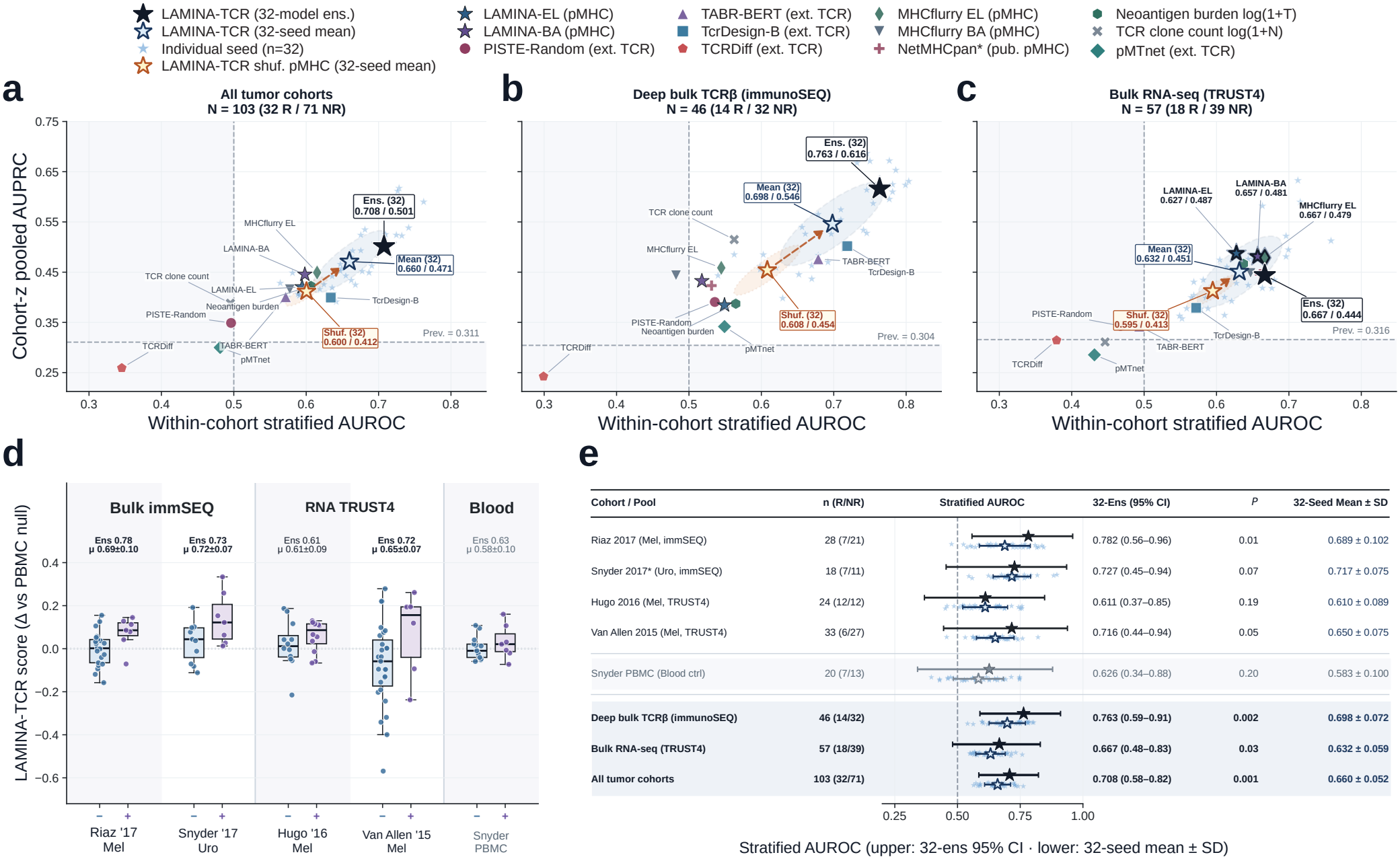
LAMINA-TCR prediction of immune checkpoint blockade response across tumor cohorts. **a–c**, Within-cohort stratified AUROC versus cohort-*z* pooled AUPRC across all evaluable tumor cohorts meeting *≥* 5 R and *≥* 5 NR per cohort (**a**: *N* = 103, 32 R / 71 NR; **b**: deep bulk TCR*β* immunoSEQ, *N* = 46, 14 R / 32 NR; **c**: bulk RNA-seq TRUST4, *N* = 57, 18 R / 39 NR). Stars denote LAMINA models, and amber-outlined stars in **a–c** show the within-cohort shuffled-pMHC control 32-seed replicate mean, alongside prior pMHC-only LAMINA-EL and LAMINA-BA ^23^. Non-star symbols denote external pan-epitope TCR models and controls (PISTE-Random, pMTnet, TABR-BERT, TcrDesign-B, TCRDiff), MHCflurry EL/BA, published NetMHCpan*, neoantigen burden log(1+*T* ), and TCR clone count log(1+*N* ). Dashed lines and shaded regions indicate random-chance AUROC (0.50) and responder prevalence. All pMHC-only baselines aggregate the patient top-5 mean across *≤* 10-mer candidate neoantigens. **d**, Patient-level 32-model LAMINA-TCR ensemble score distributions (Δ vs. PBMC null; dotted line at 0) for non-responders (*−*, blue) and responders (+, purple) across each tumor cohort and the peripheral-blood control (Snyder PBMC, *n* = 20). Boxes show interquartile ranges with medians, whiskers span 1.5*×* IQR, and per-cohort ensemble AUROC (Ens) and individual model mean *±* SD (*µ*) appear above each pair. **e**, Tabular forest summary reporting both the 32-model ensemble (upper star, 95% stratified bootstrap CI over 3,000 replicates, and one-sided within-cohort label-permutation *P* -value over 5,000 permutations) and the individual mean *±* SD (lower outlined star and individual seed stars) across individual cohorts, Snyder PBMC blood control, and pooled summaries.

Across the shallower bulk RNA-seq TRUST4 pool (*N* = 57; 18 R / 39 NR; prevalence 0.316), where repertoire recovery drops to a median of 12 clonotypes in Van Allen (down to *k*_*p*_ = 1 clonotype), size-matched PBMC calibration preserved positive discrimination for the LAMINA-TCR ensemble (AUROC 0.667, 95% CI 0.48–0.83, *P* = 0.035; AUPRC 0.444; individual mean 0.632 *±* 0.059 AUROC / 0.451 *±* 0.071 AUPRC), exceeding external TCR predictors (0.379–0.572 AUROC, 0.285–0.379 AUPRC) and matching the top tumor-intrinsic pMHC presentation predictor on AUROC (MHCflurry EL 0.667 / 0.479; NetMHCpan* 0.660 / 0.446; LAMINA-BA 0.657 / 0.481; Fig. 3c). We hypothesize that in the absence of a sufficiently deep TCR library, the probability of neoantigen presentation provides a comparable or stronger signal than the few recognition scores of a shallow TCR repertoire. Overall, these results are consistent with greater clonotype coverage strengthening sequence-matched response prediction.

Inspecting individual cohorts confirmed positive separation in every tumor cohort alongside non-significant discrimination in peripheral blood (Fig. 3d,e). Responders showed elevated LAMINA-TCR scores in Riaz 2017 (ensemble AUROC 0.782, 95% CI 0.56–0.96, *P* = 0.013; AUPRC 0.538; individual mean 0.689 *±* 0.102), Snyder 2017 tumor (0.727, 0.45–0.94, *P* = 0.065; individual mean 0.717 *±* 0.075; 0.753, *P* = 0.043 and mean 0.719 *±* 0.078 when including native peptides up to 25 residues), Van Allen 2015 (0.716, 0.44–0.94, *P* = 0.052; individual mean 0.650 *±* 0.075), and Hugo 2016 (0.611, 0.37–0.85, *P* = 0.19; individual mean 0.610 *±* 0.089). Matched peripheral-blood PBMC repertoires from Snyder et al. remained non-significant (ensemble AUROC 0.626, 95% CI 0.34–0.88, *P* = 0.20; individual mean 0.583 *±* 0.100; external TCR models 0.242–0.571; Fig. 3d,e), consistent with dilution of tumor-reactive clonotypes in unenriched peripheral blood relative to the tumor microenvironment.

To determine whether performance persists across therapeutic strata and distinguish sequence-matched recognition from tumor mutation load or generic T-cell infiltration, we examined subgroup AUROC and baseline controls on the *N* = 103 dataset (Fig. 4). Across major immunotherapy subgroups (Fig. 4b), the LAMINA-TCR 32-model ensemble led or tied six of seven tumor strata—leading melanoma (*n* = 85: 0.704 ensemble / 0.650 mean vs. 0.629 TcrDesign-B and 0.627 MHCflurry EL), urothelial/anti-PD-L1 (*n* = 18: 0.727 ensemble / 0.717 mean vs. 0.701 TABR-BERT and 0.662 TcrDesign-B), anti-PD-1 (*n* = 52: 0.698 ensemble / 0.650 mean vs. 0.646 TcrDesign-B and 0.612 TABR-BERT), and deep immunoSEQ profiling (*n* = 46: 0.763 ensemble / 0.698 mean vs. 0.719 TcrDesign-B and 0.679 TABR-BERT), and tying MHCflurry EL on shallow TRUST4 (*n* = 57: 0.667 ensemble / 0.632 mean vs. 0.667 MHCflurry EL and 0.572 TcrDesign-B)—while pMHC predictors led anti-CTLA-4 (*n* = 33: 0.735 MHCflurry BA vs. 0.716 ensemble / 0.650 mean LAMINA-TCR and 0.599 TcrDesign-B). Within-cohort *z*-scores of the LAMINA-TCR 32-model ensemble were weakly correlated with neoantigen burden log(1+*T* ) (Spearman *ρ* = +0.143, *P* = 0.15; individual mean +0.091 *±* 0.067; Fig. 4c): combining above-mean LAMINA-TCR score with above-mean neoantigen burden yielded a 48.5% response rate (High TCR + High neoAg: 16/33 R), compared with 27.3% for High TCR only (6/22 R), 27.3% for High neoAg only (6/22 R), and 15.4% when both markers were low (4/26 R). Finally, intratumoral TCR repertoire ecology features alone—computed strictly from clonotype template counts without antigen specificity—remained at random chance across *N* = 103 patients (TCR Shannon diversity *H*: 0.516 [0.38–0.65], *P* = 0.41; TCR clone count log(1 + *N* ): 0.495 [0.36–0.64], *P* = 0.54; TCR clonality: 0.475 [0.35–0.60], *P* = 0.65; TCR top-1 clone share: 0.450 [0.31–0.59], *P* = 0.77), confirming that repertoire diversity and clonal expansion alone do not explain the clinical signal (Fig. 4d).

**Figure 4:**
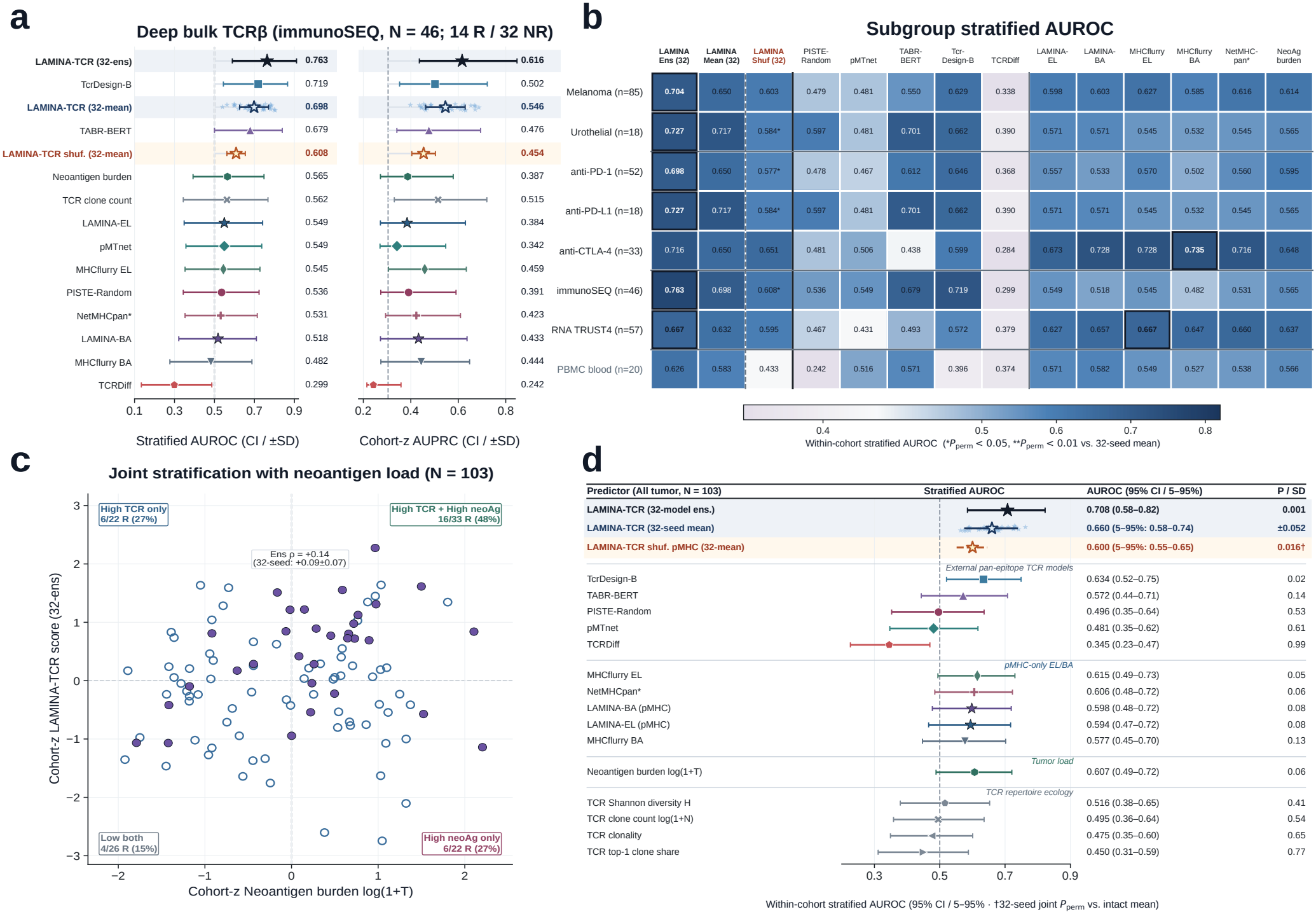
Subgroup generalization, neoantigen load stratification, and external baseline controls on checkpoint blockade cohorts. **a**, Deep bulk TCR*β* (immunoSEQ, *N* = 46; 14 R / 32 NR) comparison across the LAMINA-TCR 32-model ensemble (95% stratified bootstrap CI, 3,000 replicates), individual model mean *±* SD (with individual seed stars), the shuffled-pMHC individual replicate mean (*±*SD across 5,000 simultaneous within-cohort permutations), and 12 baseline predictors reporting within-cohort stratified AUROC (left) and cohort-*z* pooled AUPRC (right). Dashed lines mark random AUROC (0.50) and cohort prevalence (0.304). **b**, Annotated 8 *×* 14 heatmap of within-cohort stratified AUROC across clinical, therapeutic, and assay tumor strata (*n* = 18–85) and the PBMC blood negative control (*n* = 20), comparing 32-model ensemble, individual mean, and shuffled-pMHC individual model replicate mean LAMINA-TCR against five external pan-epitope TCR models (identically scored via the size-matched hypergeometric PBMC-calibrated rule over unbounded native logits), five pMHC-only EL/BA models, and neoantigen burden. Bold text and black cell outlines mark the top predictor in each tumor row. **c**, Scatter plot of cohort-*z* neoantigen burden log(1 + *T* ) versus cohort-*z* LAMINA-TCR 32-model ensemble score across all *N* = 103 tumor patients (filled purple circles, responders; open blue circles, non-responders; ensemble Spearman *ρ* = +0.143, *P* = 0.15; individual mean +0.091 *±* 0.067), with responder counts and rates shown in each quadrant. **d**, Tabular baseline comparison on all *N* = 103 tumor patients contrasting the LAMINA-TCR 32-model ensemble (95% stratified bootstrap CI and one-sided permutation *P* ), individual mean (5–95% seed interval and *±*SD), and shuffled-pMHC individual replicate mean (5–95% permutation interval and joint *P*_perm_ marked *†*) against external pan-epitope TCR models, five pMHC-only EL/BA predictors, tumor neoantigen burden, and four antigen-agnostic TCR repertoire ecology baselines computed from clonotype template counts (TCR Shannon diversity *H*, clone count log(1 + *N* ), clonality, and top-1 clone share).

To directly test whether clinical discrimination benefits from information garnered from TCR–pMHC specificity rather than repertoire composition, target-set size, or general TCR-avidity alone, we performed 5,000 simultaneous within-cohort pMHC permutations across all 32 checkpoints (Methods). Specifically, we took the neoantigen populations sequenced in each patient and randomly paired the populations with unrelated patients, then measured performance of the LAMINA-TCR scores. If LAMINA-TCR is truly producing scores dependent on TCR–pMHC specificity, the discrimination in the shuffled cohort should be poorer than in the correctly paired cohorts. Across all tumor cohorts (*N* = 103), permuting candidate neoantigens across patients lowered the individual mean from 0.660 AUROC / 0.471 AUPRC to 0.600 *±* 0.029 AUROC (5–95%: 0.55–0.65; joint *P*_perm_ = 0.016) and 0.412 *±* 0.029 AUPRC (*P*_perm_ = 0.024; Fig. 3a, Fig. 4d). On deep bulk TCR*β* immunoSEQ cohorts (*N* = 46), shuffled pMHCs dropped from 0.698 / 0.546 to 0.608 *±* 0.046 AUROC (*P*_perm_ = 0.023) and 0.454 *±* 0.050 AUPRC (*P*_perm_ = 0.037), falling below unshuffled TcrDesign-B and TABR-BERT (Fig. 3b, Fig. 4a), with significant separation in anti-PD-1 (0.650 vs. 0.577 *±* 0.035, *P*_perm_ = 0.012) and urothelial/anti-PD-L1 (0.717 vs. 0.584 *±* 0.079, *P*_perm_ = 0.040) alongside a consistent drop in melanoma (0.650 vs. 0.603*±*0.031, *P*_perm_ = 0.058), whereas shallow RNA-seq TRUST4 (*N* = 57) showed a non-significant shift (0.632 vs. 0.595 *±* 0.036, *P*_perm_ = 0.15; Fig. 3c, Fig. 4b). Because additive repertoire (e.g., the patient’s T cells generally show high cross-reactivity regardless of neoantigen set) and target-set main effects (e.g., a patient’s neoantigens are generally immunogenic regardless of TCR specificity) can still contribute to raw scores, we further isolated a pure double-centered matched-pair interaction *γ*_*pp*_ to isolate the predictive effect of solely the patient’s TCR–pMHC scores (Methods). On deep bulk TCR*β* immunoSEQ (*N* = 46), *γ*_*pp*_ remained strongly predictive (32-model ensemble AUROC 0.705, 95% CI 0.55–0.85, *P* = 0.018; individual mean 0.641 *±* 0.081, simultaneous permutation *P* = 0.014; 31/32 seeds *>* 0.50), where responders showed positive matched-pair excess (mean +0.034, one-sided Wilcoxon *P* = 0.015) while non-responders did not (*−*0.007, *P* = 0.83). Across all *N* = 103 tumor patients, *γ*_*pp*_ showed a consistent borderline positive signal (ensemble AUROC 0.600, 95% CI 0.48–0.71, *P* = 0.063; individual mean 0.566 *±* 0.067, simultaneous permutation *P* = 0.053; 26/32 seeds *>* 0.50) with no correlation to neoantigen burden (*ρ* = *−*0.118, *P* = 0.24), while shallow TRUST4 remained at chance (ensemble AUROC 0.523, *P* = 0.40).

## 3 Discussion

We show that a simple model built with the right inductive biases can deliver interpretable, state-of-the-art performance on a wide range of predictive tasks associated with pMHC and TCR activity. LAMINA-TCR computes latent motifs over each input sequence, evaluates their cross-chain pairwise inner products, and sums the weighted interaction terms into a calibrated logit. This compact architecture surpasses fine-tuned Hi-TPH protein-language-model baselines on both single- and paired-chain held-out recognition benchmarks trained on the same data. We hypothesize this improved generalization is attributable to the highly constrained bilinear model family, low-parameter count, and intentional design of inductive biases. Frozen recognition logits also separate external viral multimer associations and receptor-linked functional positives from controls, and when applied zero-shot to pretreatment patient tumor repertoires across four checkpoint blockade studies (*N* = 103), an ensemble of 32 pooled-corpus LAMINA-TCR checkpoints predicts clinical objective response ahead of five external pan-epitope TCR models, dedicated pMHC-only presentation predictors, tumor neoantigen burden, TCR repertoire ecology metrics, and within-cohort shuffled-pMHC controls.

Modeling each molecular interface as weighted inner products over linear sequence windows avoids nonlinearities between motif extraction and summation, allowing models with 13.4–26.8 million parameters to train from scratch on a single desktop workstation GPU. This removes the multi-million-dollar pretraining stage required by large protein language models while retaining analytical decomposition of every sequence-pair branch.

In the clinical setting, rigorous control comparisons help isolate what drives checkpoint blockade prediction: repertoire-level ecology summaries (Shannon diversity, clonality, total clone count, and top-clone share) show no predictive discrimination on the same *N* = 103 patients, dedicated pMHC-only presentation models and external pan-epitope TCR predictors trail on deep tumor repertoires and the combined cohorts, within-cohort pMHC shuffling significantly degrades performance (*P*_perm_ = 0.016 across all tumor and 0.023 on deep immunoSEQ) while the double-centered interaction *γ*_*pp*_ preserves signal (*P* = 0.018 on immunoSEQ), and matching peripheral-blood PBMC repertoires remain non-significant (0.626 ensemble, *P* = 0.20, individual model mean 0.583 *±* 0.100 vs. 0.763 ensemble / 0.698 mean across tumor immunoSEQ and 0.782 in Riaz). Notably, calibrating the top-50 tail excess over *K ≤* 1,000 clonotypes against an exact size-matched hypergeometric null from an external PBMC bank avoids cross-patient label or cohort contamination while delivering reproducible multi-seed performance (*N* = 103 individual model mean 0.660 *±* 0.052, ensemble 0.708, *P* = 0.0010) and preserving positive separation in shallower RNA-seq TRUST4 repertoires (ensemble AUROC 0.667, *P* = 0.035). Together, these contrasts indicate that clinical signal arises specifically from sequence-matched intratumoral TCR–neoantigen interactions rather than bulk infiltration or presentation alone.

Several caveats apply to these findings. Although TetTCR-SeqHD multimer controls are observed-negative measurements, they remain bounded by assay drop-out and false-negative rates, and functional assay controls are synthetic mismatches which have not been directly observe to be non-binders. Additionally, because IEDB cytokine readouts overlap and the model receives no assay-context indicator, raw logits do not distinguish among specific effector cytokines or yield calibrated single-pair activation probabilities. Correlation of LAMINA-TCR logits with cytotoxicity and cytokine secretion likely reflects downstream coupling between TCR–pMHC binding strength and residence time, as kinetic proofreading models link sustained engagement to T-cell activation ^44,45^, although binding-to-function mapping remains multifactorial and not yet fully characterized.

With respect to immune checkpoint blockade, our clinical evaluation is retrospective across four openly accessible cohorts (*N* = 103) spanning three melanoma studies and one urothelial carcinoma study; three smaller public cohorts failing the *≥* 5-per-class balance criterion (including the two scTCR-seq cohorts) were excluded from primary analysis. While exact size-matched hypergeometric PBMC calibration eliminates dependence on tumor-cohort donor matching and evaluates each patient against a fixed external peripheral-blood reference bank with minimal neoantigen-count correlation (*ρ* = +0.143, *P* = 0.15), the clinical score relies on that external blood reference panel, uses bulk CDR3*β* sequences without *α*-chain pairing, and exhibits wider seed-to-seed variance in shallower RNA-seq TRUST4 repertoires. Prospective validation in deeply profiled, paired-chain tumor cohorts will be essential before clinical translation. While paired CDR3*αβ* sequencing is considerably more challenging and costly^46,47^, we hypothesize the greater specificity will lead to improved discrimination.

Within these bounds, the combined results establish that an austere, inspectable motif-interaction architecture pairs competitive predictive accuracy with zero-shot generalization from molecular binding and functional assays to patient immunotherapy response.

## 4 Methods

### 4.1 Overall design

This study evaluates latent motif interaction aggregation (LAMINA) across molecular TCR recognition, functional activation, and clinical immunotherapy response. Core CDR3*β* and paired CDR3*αβ* checkpoints were trained on Hi-TPH ^9^ Levels II and III and evaluated against pLM baselines on processed IMMREP2023 splits, TetTCR-SeqHD multimer binding, and IEDB functional readouts. We strictly distinguish observed-zero multimer negatives and synthetic receptor mismatches. To test generalization to the clinical setting, ensemble of 32 independent pooled-corpus checkpoints (pooled_linear) was trained across deduplicated public paired-chain recognition corpora and evaluated zero-shot across four pretreatment ICB tumor cohorts and a matched peripheral-blood control in an effort to predict RECIST-defined ^29^ tumor progression.

### 4.2 Model architecture

The base motif-interaction formulation is introduced in Chen et al. ^23^, though slight modifications were required to allow the model to accept more than two separate sequences.

#### Multiple sequence inputs and summed interactions

For TCR recognition, let *S* denote the input track set comprising peptide, class I HLA pseudosequence, and CDR3*β*, adding CDR3*α* for paired-chain models. Amino-acid and positional embeddings are shared across all tracks, while each track has dedicated bias-free convolutional motif filters which produce latent motif representations from the embedded amino-acid sequence. Let **h**_*s,g*_ ∈ R^*K*^ denote the position-summed latent motif vector (where *K* is the feature dimension of each motif filter) for filter *g* ∈ *{*1, …, *G}* of sequence *s*, and let *N*_*s*_ denote its total count of valid motif windows. Every unordered chain pair *{s, t}* ⊂ *S* has learned motif-coupling weights 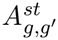 defining a length-normalized pairwise interaction score

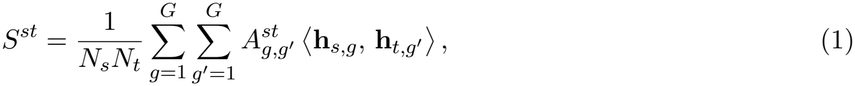

and the full recognition logit sums these pairwise branch scores plus a scalar bias:

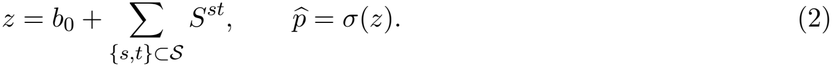

The single-chain CDR3*β* architecture sums peptide–HLA, CDR3*β*–peptide, and CDR3*β*–HLA interactions, whereas the paired-chain model adds CDR3*α*–peptide, CDR3*α*–HLA, and CDR3*α*–CDR3*β* branches. Neither within-chain products nor higher-order multi-way terms are included, and a single learned scalar offset *b*_0_ precedes the logistic function. For paired-chain checkpoints evaluated on bulk CDR3*β*-only repertoires, evaluating the *β*-side branches (peptide–HLA, CDR3*β*–peptide, CDR3*β*–HLA) while holding *α*-branch contributions zero is algebraically identical to full forward evaluation with an all-padding CDR3*α* input.

#### Parameterization and dimensions

In the Hi-TPH benchmarks, each sequence track uses embedding dimension *D* = 256 and latent motif dimension *K* = 32, with four filters learned per kernel width 1–16 across *G* = 64 motif banks (13,396,993 total parameters for Level II CDR3*β* and 17,867,777 for Level III paired CDR3*αβ*). The pooled-corpus model used for clinical ICB repertoire scoring increases the latent motif dimension to *K* = 48 and supports lengths up to 25 residues for peptides and CDR3*α*/*β* chains (26,780,673 parameters).

### 4.3 TCR recognition training

#### Data and preprocessing

For head-to-head pLM benchmarks, models were trained on the supplied filtered fold-0 positive records from Hi-TPH Levels II and III^9^, comprising 60,160 and 21,678 training examples, respectively. Level II provides peptide, HLA, and CDR3*β*; Level III in addition supplies paired CDR3*α* chains. HLA alleles are represented by canonical 34-residue class I pseudosequences^27^. We observed that CDR3 strings in the Hi-TpH dataset and other public datasets inconsistently include the conserved terminal cysteine and phenylalanine anchors, so we standardize input formatting by removing the leading C and trailing F residues only when both flanked a sequence; otherwise the sequence remained unmodified. We refer to this process as the strip-cf rule. Training peptides in Hi-TPH spanned 8–10 residues.

#### Data and training

Each positive training tuple was paired with a donor-swapped negative constructed by sampling an alternate TCR receptor from the dataset while holding the peptide and HLA fixed, following the Hi-TPH protocol^9^. Candidate donor receptors known to bind the same peptide in the raw training-positive table were rejected, and paired *αβ* chains were always swapped together. Negative draws and batch ordering were reshuffled each epoch, while validation used fixed balanced positive/donor-negative splits constructed from supplied validation positives.

Both Hi-TPH checkpoints trained from scratch for 16 epochs with AdamW (learning rate 10^*−*3^, weight decay 0.01, default moments), 64 linear warm-up steps followed by cosine decay, while capping gradient norms at 1.0. Mini-batches paired 128 positives with 128 negatives using fixed data and model seeds. Optimization minimized an equal sum of binary cross-entropy on logits and a Smooth-AP ranking objective ^48^:

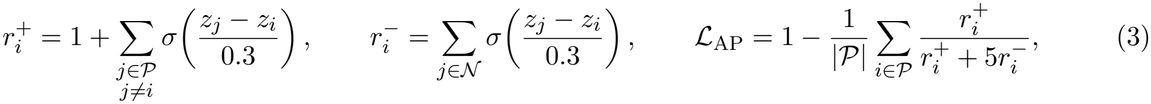

for positive example *i* with logit *z*_*i*_, where *P* and *N* index batch positives and negatives. Models were fit in BF16 autocast with float32 interaction accumulation and deterministic cuDNN kernels enabled on an NVIDIA DGX Spark workstation. Validation trapezoidal AUPRC selected epochs 15 and 11 for Levels II and III, respectively, and these checkpoints were frozen before evaluation.

### 4.4 T-cell receptor recognition benchmarks

#### IMMREP2023

We evaluated LAMINA-TCR on the Hi-TPH-processed IMMREP2023 tables ^6,9^: 2,848 Level II records (455 positives, 2,393 negatives) and 2,978 Level III records (512 positives, 2,466 negatives), ensuring direct comparison across checkpoints. Following the Hi-TPH benchmark convention, we report pooled AUROC and trapezoidal area under the precision–recall curve.

#### Baselines and scoring

Baseline pLM checkpoints released by Hi-TPH included ESM2-8M, -35M, -150M, and -650M ^10^, AMPLIFY-120M and -350M ^12^, ProtBERT^11^, and TAPE^49^, plus AMPLIFY-120M-base at Level II. Baseline tokenizers, input ordering, padding conventions, and native CDR3 boundaries were preserved, whereas LAMINA-TCR applied the terminal strip-cf rule. Functional evaluations used raw model logits without calibration or external refitting. Five-model multimer and functional panels comprise paired-chain LAMINA-TCR, ESM2-650M, AMPLIFY-350M, ProtBERT, and TAPE.

### 4.5 Human T cell recognition across pathogens

We evaluated recognition of peptide–HLA targets using *ex vivo* single-cell multimer measurements from human donors (TetTCR-SeqHD, GEO GSE246491) ^25^. Using the three deposited reagent annotation tables, we mapped reported positive calls to peptide and HLA identities and deduplicated repeated observations. We excluded ambiguous reagent identities and noncanonical sequences. To give all models the same inputs, we required native CDR3*α* and CDR3*β* lengths of at most 19 residues each, peptide lengths of at most 10 residues, and HLA pseudosequences of exactly 34 residues. Sequences were used without truncation.

For each positive, we randomly selected a different paired *αβ* TCR as a control for the same peptide–HLA target, without replacement within each target group. A receptor was eligible only if every observed cell carrying it had a recorded count of zero for the target reagent, it was not called positive for that reagent, and at least one observed cell carrying it was profiled in an experiment whose assay panel actively stained that reagent (restricting peptide_1/peptide_2 reagents to Chips 1–3, peptide_3 HLA-A*02:01 reagents to Chips 4–6, and HLA-A*03:01 reagents to Chip 6). Where an actively stained reagent had fewer strict observed-zero controls than positives (COV-S-094, 54 controls), positives were randomly subsampled without replacement to preserve exact 1:1 matching.

The pooled analysis included all 1,235 matched pairs (783 SARS-CoV-2, 221 influenza A, 99 CMV, 74 EBV, 53 seasonal coronavirus, three HCV, and two human antigen pairs). The pathogen-stratified analysis shows the five groups with at least ten pairs.

### 4.6 Receptor-linked functional assays

#### Source and eligibility

IEDB receptor exports were linked to assay records by assay identifiers (retrieved 2026-11-08) ^26,50^. We required human receptor species, class I HLA with a resolved pseudosequence, an exact unmodified linear peptide, unambiguous paired CDR3 sequences, and the common model input limits above. Within each endpoint, conflicting positive/negative molecular inputs were removed and repeated CDR3*α*–CDR3*β*–peptide–HLA tuples were deduplicated. To prevent training-set leakage, positives whose strip-cf-normalized CDR3*α*–CDR3*β*–peptide–HLA input appeared in the Hi-TPH Level III training set were excluded from evaluation. Cytotoxicity records comprised chromium-release, in-vitro-assay, and biological-activity annotations. Cytokine groups were IL-2, TNF-*α*, and IFN-*γ* release measured by ELISA, ELISPOT, or cytometric bead array; intracellular staining assays were excluded. We refer to the original works for detailed methodology on the creation of these datasets.

#### Control construction

Because there were no assay data available to allow one to derive negatives, evaluations use positive functional records against synthetic same-HLA receptor mismatches drawn from the distinct paired receptors among positives in the same assay and HLA group while retaining the anchor peptide and HLA. Normalized CDR3*β*–peptide combinations reported positive in the loaded IEDB or Malone source lists were rejected, and anchors without an eligible donor were omitted. For cytotoxicity evaluation, each overlap-free positive was paired with a single uniformly sampled eligible mismatch (174 pairs). For cytokine release (27 IL-2, 22 TNF-*α*, and 259 IFN-*γ* overlap-free positives), each positive *i* was compared individually against all *k*_*i*_ eligible same-HLA mismatch donors for that peptide–HLA (186, 477, and 5,463 unique mismatch controls across the three assays) to eliminate single-draw sampling variance while retaining individual pairwise ranking against each negative control.

#### Statistics and interpretation

For each cytokine positive *i*, we computed its per-anchor win rate 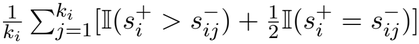 against its *k*_*i*_ eligible mismatch controls, directly quantifying whether the positive ranks above its same-pMHC negatives on average. We tested whether *w*_*i*_ *>* 0.5 across the *n* positives using one-sided Wilcoxon signed-rank tests (Pratt treatment of zeros and continuity-corrected normal approximation; all-zero differences receive *P* = 1). Because the hypothesis is the conjunction that a model ranks positives above controls across all three cytokine assays simultaneously, no multiple-testing correction across the three assays is required under the intersection–union test principle (*α* = 0.05). For visualization (Fig. 2f), negative controls were weighted by 1*/k*_*i*_ per anchor so positives and controls carry equal total weight in within-assay standardization and boxplots.

### 4.7 Pooled-corpus TCR recognition model for clinical repertoire scoring

We trained 32 independent frozen pooled-corpus checkpoints (26,780,673 parameters each) under the separate-branch paired CDR3*αβ* formulation (Eq. (2)) with *D* = 256, *K* = 48, four filters across widths 1–16, and input ceilings of 25 residues for peptides, CDR3*α*, and CDR3*β* alongside 34-residue HLA pseudosequences. Training positives integrated deduplicated human paired CDR3*αβ*–pMHC interactions from Hi-TPH Levels III/IV^9^, IEDB^26^, EPACT^51^, TCRcube ^52^, TCRDiff^43^, TcrDesign-B^42^, UpTCR^53^, pMTnet-omni ^54^, and StriMap ^55^ (959,153 source evidence rows before screening). Applying strict overlap exclusion removed every input tuple, known study-level copy, or projected *β*-chain match present in the IMMREP2023, TetTCR-SeqHD, IEDB functional, or external TCR benchmark sets, leaving 66,905 unique positive paired-chain tuples across 1,751 unique peptides, 65 HLA class I pseudosequences, and 60,410 unique paired receptors.

Each checkpoint trained from random initialization for 16 epochs (8,368 steps on an NVIDIA GB10 workstation with deterministic cuDNN kernels enabled) using AdamW (learning rate 10^*−*3^, weight decay 10^*−*3^, 512 warm-up steps, cosine decay, gradient clipping 1.0, batch size 256 with donor-swapped negatives), minimizing 0.25 *L*_BCE_ + 0.75 *L*_AP_ (*τ* = 0.3, negative weight 5.0). For bulk TCR*β*-only repertoires, patient inference evaluated only the peptide–HLA, CDR3*β*–peptide, and CDR3*β*–HLA interaction branches plus the scalar offset *b*_0_ (omitting the three CDR3*α* branches); because Eq. (2) sums branches linearly with no cross-branch nonlinearities, this *β*-only submodel is algebraically identical to evaluating the full paired-chain checkpoint with an all-padding CDR3*α* input. Sequence-exposure auditing of this pooled training/selection corpus against all 84,426 candidate neoantigen pMHC rows across the four included tumor cohorts (7,240 Riaz, 6,014 Snyder tumor, 61,479 Hugo, 9,693 Van Allen) plus 6,350 rows in Snyder PBMC confirmed 0 exact pMHC overlaps in Riaz, Snyder tumor, Van Allen, and Snyder PBMC, and 1 single overlapping pMHC tuple (IYLDLPWYL in Hugo; 1/84,426 = 0.001% of tumor target rows).

### 4.8 Immune checkpoint blockade clinical evaluation

#### Cohort assembly and eligibility

We systematically assembled all openly accessible pretreatment clinical ICB cohorts with matched tumor WES-derived neoantigens, patient HLA class I typing, intratumoral TCR repertoires, and strict RECIST objective response endpoints (complete or partial response vs. stable or progressive disease). To prevent noisy few-sample AUROC artifacts, primary cohorts were required to contain at least five responders and five non-responders. Four tumor cohorts met this criterion (*N* = 103 patients; 32 R / 71 NR): (i) Riaz et al. 2017^30^ (melanoma, nivolumab, bulk tumor immunoSEQ TRB, *n* = 28, 7 R / 21 NR); (ii) Snyder et al. 2017 tumor ^31^ (urothelial carcinoma, atezolizumab, bulk tumor immunoSEQ TRB, *n* = 18 strict RECIST, 7 R / 11 NR); (iii) Hugo et al. 2016^34^ (melanoma, anti-PD-1 [pembrolizumab/nivolumab], bulk tumor RNA-seq TRUST4 TRB^32,33^, *n* = 24, 12 R / 12 NR); and (iv) Van Allen et al. 2015^35,36^ (melanoma, ipilimumab, bulk tumor RNA-seq TRUST4 TRB, *n* = 33 strict RECIST, 6 R / 27 NR). All 24 pretreatment peripheral-blood mononuclear cell immunoSEQ donors from Snyder et al. 2017 formed the external PBMC reference bank (strictly excluding self by patient identifier), while the *n* = 20 strict-RECIST PBMC subset served as the matched non-tumor negative control. Three public cohorts falling below the *≥* 5-per-class cutoff were excluded: Riaz RNA-only non-overlapping patients (2 R / 13 NR), Yost et al. 2019 BCC scTCR-seq (4 R / 3 NR) ^37^, and Caushi et al. 2021 post-neoadjuvant NSCLC scTCR-seq (4 R / 5 NR) ^38^.

#### Size-matched PBMC-calibrated repertoire scoring

Within each cohort, clonotypes were formatted with the strip-cf rule, filtered to canonical amino-acid sequences of length *≤* 21, deduplicated by summing template counts, sorted by descending abundance, and capped at the top 1,000 clonotypes (likewise capping each of the 24 Snyder PBMC reference donors at their top 1,000 clonotypes). Candidate mutant neoantigens were filtered to canonical *≤* 10-mer peptides paired with HLA class I alleles having resolved 34-residue pseudosequences. Raw upper-tail repertoire scores are confounded by both target count and sequencing depth: patients with more candidate neoantigens yield higher per-clonotype maxima for *any* repertoire, and averaging the top-*k* scores increases purely by chance with the number of observed clonotypes *m*_*p*_ (ranging from fewer than 50 clones in shallow RNA-seq samples to 1,000 in deep immunoSEQ repertoires). To remove both effects without Monte Carlo subsampling variance, we benchmark each patient against the exact analytical expectation of a size-matched random draw from an external healthy PBMC bank scored against that same patient’s neoantigens. For each patient *p* with *m*_*p*_ *≤* 1,000 retained clonotypes 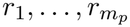, candidate neoantigen target set *T*_*p*_, and external PBMC reference pool *B*_*p*_ (*N*_*b*_ = 24,000 clonotypes for non-Snyder cohorts and 23,000 for Snyder tumor or PBMC patients after excluding the matched donor), each clonotype *r* was assigned its maximum predicted interaction logit under checkpoint *s*, 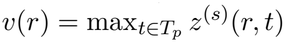, yielding patient order statistics 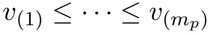 and PBMC reference order statistics 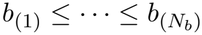. Setting *m*_eff_ = min(*m*_*p*_, *N*_*b*_) and *k*_eff_ = min(50, *m*_eff_), the repertoire score subtracts the exact analytical hypergeometric expectation for an *m*_eff_-clonotype without-replacement draw from *B*_*p*_:

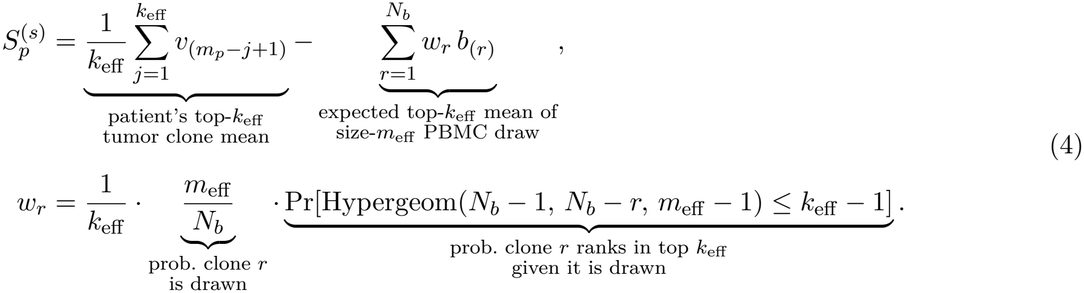

For shallow repertoires with *m*_eff_ *≤* 50, *w*_*r*_ = 1*/N*_*b*_ identically, reducing smoothly to the patient mean minus PBMC reference mean without collapsing when *m*_*p*_ = 1. Every score depends solely on patient *p*’s clonotypes, candidate neoantigens, and the fixed external PBMC bank without accessing clinical labels or referencing other tumor patients. We report both per-seed summary statistics (mean *±* SD and 5–95% range across all seeds) and the 32-model score-mean ensemble 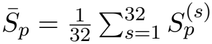.

#### Baselines and clinical statistics

Five external pan-epitope TCR–pMHC predictors with released checkpoints accommodating class I HLA alleles and *≤* 10-mer neoantigens were scored identically to LAMINA-TCR across every patient’s abundance-ranked Top *K ≤* 1,000 native canonical CDR3*β* clonotypes and all *≤* 10-mer candidate neoantigens: PISTE-Random^39^ (sliding-attention transformer), pMTnet ^40^ (transfer-learned Atchley/BLOSUM50 architecture paired with NetMHCpan class I allele nomenclature), TABR-BERT^41^ (two-tower BERT encoders using 37-residue MHCflurry allele pseudosequences), TcrDesign-B^42^ (tcrdesign_b_pan.pt conditioned on 34-residue HLA pseudosequences with masked missing *α*-chain and X V/J placeholders), and TCRDiff ^43^ (tcr-pmhc-binding-subsample-2 evaluated in native *β*-only mode with 175-residue HLA class I groove sequences and IMGT-resolved TRBV CDR1*β*/CDR2*β* loops from source archives, falling back to missing loops when unresolved). Because bounded probability/tanh outputs and reference-library percentiles compress, saturate, or quantize upper tails under tail-minus-bank aggregation, all five external TCR comparators were evaluated over unbounded native pre-activation logits using the identical size-matched hypergeometric PBMC-calibrated rule in Eq. (4) against the same 24-donor Snyder PBMC bank (excluding self). Five dedicated pMHC-only predictors were evaluated via patient top-5 mean across all *≤* 10-mer candidate neoantigen pMHCs: prior LAMINA-EL (presentation) and LAMINA-BA (*−* log_10_ IC_50_-normalized logit) ^23^, MHCflurry 2.2.1 presentation score (EL) and *−* log_10_(affinity) (BA)^3^, and published NetMHCpan* (negated percentile ranks for Riaz, Snyder, and Van Allen ^2^, and MHCflurry 2.2.1 ranks for Hugo). Clinical burden and repertoire ecology controls comprised neoantigen burden log(1 + *T* ) and four antigen-agnostic metrics computed across each patient’s full repertoire template counts *c*_*i*_ (*p*_*i*_ = *c*_*i*_*/* ∑_*j*_ *c*_*j*_ over *N* clonotypes): Shannon diversity *H* = *−* ∑_*i*_ *p*_*i*_ ln *p*_*i*_, clone count log(1 + *N* ), clonality 1 *− H/* ln *N* (0 if *N* = 1), and top-1 clone share max_*i*_ *p*_*i*_.

To eliminate Simpson’s paradox across cohorts with different response rates (0.182 in Van Allen to 0.500 in Hugo), primary discrimination was measured by within-cohort stratified AUROC: ∑_*c*_ *U*_*c*_*/* ∑_*c*_ *n*_*R,c*_*n*_*NR,c*_, summing exact Mann–Whitney concordant-pair statistics strictly within each cohort *c*. Precision–recall summaries report cohort-*z* pooled AUPRC after unlabeled sample *z*-standardization (ddof=1) within each cohort. Stratified 95% confidence intervals used 3,000 within-cohort class-stratified bootstrap replicates, and one-sided statistical significance used 5,000 within-cohort label permutations ((#*{*perm *≥* obs *−* 10^*−*12^*}* + 1)*/*5001). Orthogonality between cohort-*z* LAMINA-TCR scores and cohort-*z* neoantigen burden was quantified by two-sided Spearman rank correlation.

#### Within-cohort shuffled-pMHC control and double-centered interaction

To isolate patient-matched TCR–neoantigen specificity, for every cohort *c* (with *n*_*c*_ eligible patients) and every checkpoint seed we evaluated the full *n*_*c*_ *×* *n*_*c*_ pairwise score matrix 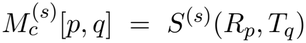 pairing patient *p*’s top-1,000 TCR*β* repertoire *R*_*p*_ against patient *q*’s candidate *≤* 10-mer neoantigen set *T*_*q*_ under Eq. (4) (excluding both donor *p* and donor *q* from the 24-donor Snyder PBMC bank in Snyder cohorts). Across *B* = 5,000 replicates, we sampled one uniformly random within-cohort permutation 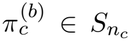 per cohort and applied it simultaneously across all 32 checkpoints, recording the 32-seed mean statistic 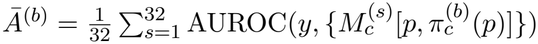 (and analogously for cohort-*z* pooled AUPRC). Because every replicate shares the exact patient cohort across all 32 seeds, the one-sided joint permutation *P* -value *P*_perm_ = (1 + #*{b* : *Ā*^(*b*)^ *≥ Ā*_intact_*}*)*/*5001 preserves inter-seed patient dependence without pseudoreplication. To additionally remove both additive repertoire (*α*_*p*_) and target-set (*β*_*p*_) main effects, we computed the double-centered matched-pair interaction

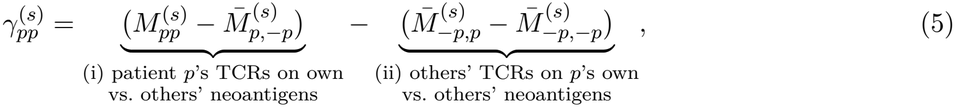

where 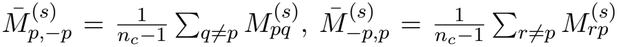 and 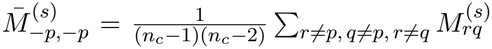 is the off-diagonal cohort mean excluding row *p*, column *p*, and all matched diagonals. Here, term (i) compares patient *p*’s repertoire against its own neoantigens relative to other patients’ neoantigens, removing any repertoire-wide main effect (*α*_*p*_, such as broadly high-scoring or cross-reactive TCR compositions). Because a patient with a larger or generically higher-scoring neoantigen set can still elevate term (i) for *any* repertoire, term (ii) measures that target-set main effect (*β*_*p*_) using unrelated patients’ TCRs against patient *p*’s neoantigens relative to the mismatched cohort background. Subtracting (ii) from (i) therefore isolates how much more strongly patient *p*’s own intratumoral TCRs recognize their own neoantigens than unrelated repertoires do. We evaluated *γ*_*pp*_ via within-cohort stratified AUROC (5,000 within-cohort label permutations for both the 32-model ensemble and simultaneously across the 32-seed mean) and one-sided Wilcoxon signed-rank tests of *γ*_*pp*_ *>* 0 within responders and non-responders.

## Data availability

Hi-TPH data and baseline checkpoints are available from https://github.com/Jiadong001/Hi-TpH and https://huggingface.co/Jiadong001/Hi-TPH-PLMs; IMMREP23 source data are available from https://github.com/justin-barton/IMMREP23. TetTCR-SeqHD data are available from GEO (GSE246491) ^25^, and functional TCR–pMHC records are distributed through IEDB^26^. Clinical checkpoint blockade inputs derive from openly released repositories: Riaz et al. (riazn/bms038_analysis GitHub^30^, HLA calls from Zapata et al. Zenodo 7546705^56^, and candidate neoantigens from Richman et al. leeprichman/Richman_2019_Cell_Systems^57^), Snyder et al. (hammerlab GitHub and Zenodo 546110) ^31^, Hugo et al. (mel_ucla_2016 on cBioPortal and liulab-dfci/TRUST4_analysis)^33,34^, Van Allen et al. (Łuksza et al. MOESM4 and liulab-dfci/TRUST4_analysis)^35,36^, Yost et al. (GEO GSE123813) ^37^, and Caushi et al. (GEO GSE176021) ^38^. External pan-epitope TCR baseline checkpoints derive from PISTE^39^, pMTnet ^40^, TABR-BERT^41^, TcrDesign ^42^, and TCRDiff^43^ public releases.

## Code availability

All source code, model configurations, frozen checkpoints, and scripts reproducing the benchmark, functional, and clinical checkpoint blockade analyses are publicly accessible in the accompanying LAMINA-TCR repository, which can be found at https://github.com/nyuolab/LAMINA-TCR.

## Author contributions

S.F.C. conceived the LAMINA framework, trained all single-chain, paired-chain, and pooled-corpus checkpoints, and conducted the molecular, functional, and clinical evaluations. R.J.S. assisted with experimental design, interpretation of results, and drafting of the manuscript. E.K.O. supervised the project, guided study design and biological interpretation, verified code reproducibility, and edited the manuscript.

